# Structural basis for recognition of human IgG and inhibition of IgG effector functions by *Trypanosoma brucei* Invariant Surface Glycoprotein 75

**DOI:** 10.64898/2026.12.18.775124

**Authors:** Ana Viana de Almeida, Jakob Hauge Mikkelsen, Annette Gudmann Hansen, Yoshiki Narimatsu, Hans H. Wandall, Steffen Thiel, Christian Brix Folsted Andersen

## Abstract

*Trypanosoma brucei*, the protozoan parasite responsible for human African trypanosomiasis, employs multiple immune-evasion strategies to establish persistent bloodstream infections. We recently identified invariant surface glycoprotein 75 (ISG75) as a receptor that binds the Fc region of host IgG and suppresses antibody-mediated effector functions. Here, we present the 3.3 Å cryo-electron microscopy structure of the ISG75–IgG1-Fc complex. ISG75 recognizes a composite epitope spanning both Fc chains and their Asn297-linked *N*-glycans. In particular, ISG75 directly contacts the terminal *N*-acetylglucosamine on the α1,3 arm of one *N*-glycan, and through binding studies we show that IgG1 glycoforms differ in their affinity for ISG75. Bound ISG75 sterically occludes the binding sites for complement component C1q and Fcγ receptors, explaining how it prevents recruitment of these immune effectors. We also generated nanobodies that inhibit ISG75 as well as invariant surface glycoprotein 65 (ISG65), the trypanosomal receptor for complement component C3, and combined them in a bispecific Fc fusion that retained binding to both receptors. Together, these findings explain how ISG75 recognizes IgG-Fc and blocks antibody effector functions and provide a basis for developing novel therapeutic approaches targeting invariant surface glycoproteins.

## Background

*Trypanosoma brucei* (*T. brucei*) is a unicellular, extracellular protozoan parasite and the causative agent of human African trypanosomiasis (HAT), commonly known as sleeping sickness. The disease, transmitted by the tsetse fly (*Glossina spp*.), is endemic to sub-Saharan Africa and is characterized by recurrent waves of parasitemia, neurological manifestations, and, if untreated, death^1^. A hallmark of *T. brucei* infection is the parasite’s remarkable ability to persist in the host bloodstream over extended periods, despite sustained immune pressure^2^.

This persistence is classically attributed to antigenic variation –a strategy by which the parasite continuously alters its dense variant surface glycoprotein (VSG) coat, thereby evading antibody recognition and clearance^3,4^.

While VSG switching is a well-established mechanism of immune evasion, it does not operate in isolation. The parasite surface also displays a set of invariant surface glycoproteins (ISGs), which maintain consistent expression and sequence across different antigenic variants^5–9^. Among these, the bloodstream form-specific invariant surface glycoprotein 75 (ISG75) is among the most abundant^6^. ISG75 is a type I transmembrane protein composed of an N-terminal ectodomain, a single transmembrane helix, and a short cytoplasmic tail^10^. The ectodomain of ISG75 features a long coiled-coil domain and a globular head domain, a configuration that suggests an extended surface projection optimized for molecular interactions above the VSG layer^11^.

ISG75 was initially implicated in the uptake of the trypanocidal drug suramin^12^, but recent work has uncovered an unexpected role in immune evasion^11^. We demonstrated that ISG75 functions as an Fc receptor by binding the Fc region of human IgG through its head domain with varying affinities across multiple IgG subclasses. By occupying the Fc region, ISG75 inhibits the binding of complement component C1q and Fcγ receptors (FcγR), thereby preventing activation of the classical complement pathway as well as antibody-dependent cellular phagocytosis and antibody-dependent cellular cytotoxicity. Consequently, ISG75 effectively neutralizes the effector functions of IgG, disabling a central axis of humoral immunity. ISG75-mediated immune evasion likely complements VSG-based antigenic variation. Whereas VSG switching minimizes antibody recognition by continuously altering the parasite surface, ISG75 most likely inactivates antibodies that successfully bind by preventing the recruitment of downstream immune effectors.

Like ISG75, invariant surface glycoprotein 65 (ISG65) has emerged as an important immune-evasion factor. ISG65 binds complement component C3 and its activated fragment C3b^13,14^. ISG65 interferes with the recognition of C3 fragments by complement receptors CR2 and CR3^15^ and accelerates factor I-mediated conversion of C3b to iC3b^16^, which may limit further deposition of C3b fragments on the parasite surface, by restricting the amplification loop of the complement system. Together with antigenic variation and ISG75-mediated inhibition of antibody effector functions, this mechanism illustrates the range of immune-evasion strategies used by *T. brucei* to establish persistent bloodstream infections.

Understanding the molecular basis of ISG75-mediated IgG recognition is essential for elucidating how *T. brucei* suppresses humoral immunity and for enabling the rational development of inhibitors that restore antibody effector function. However, despite the established immune-suppressive activity of ISG75, the structural basis of its interaction with IgG remains unknown. Here, we present the cryo-electron microscopy (cryo-EM) structure of the ISG75–IgG1-Fc complex, providing the first high-resolution view of this host–parasite interaction. The structure reveals that ISG75 binds a region on IgG1-Fc that directly overlaps with the binding sites for complement component C1q and FcγR, thereby elucidating how ISG75 suppresses IgG-mediated immune responses.

## Results

### Structure determination of ISG75–IgG-Fc

We determined the cryo-EM structure of the ISG75 ectodomain (residues 29–468) in complex with the human IgG1-Fc fragment. To facilitate structure determination, ISG75 was stabilized by binding a high-affinity anti-ISG75 nanobody (nb20). The resulting ternary complex was subjected to single-particle cryo-EM, yielding a three-dimensional reconstruction at an overall resolution of 3.3 Å (Figure 1A, Supplementary Figure 1 and Supplementary Table 1). Well-defined density was observed for most components of the complex, except for the ISG75 coiled-coil domain (residues 288–468), which was not resolved in the reconstruction, consistent with conformational flexibility. The IgG1 hinge region linking the Fc fragment to the Fab arms in intact IgG1 was only partially resolved. Well-defined density was observed for the Asn297-linked *N*-glycan in both Fc chains, extending to a terminal *N*-acetyl-D-glucosamine (GlcNAc) residue on the α1,3 arm and a terminal galactose residue on the α1,6 arm, corresponding to the G1F glycoform, which is one of the predominant glycoforms of human serum IgG1 (Supplementary Figure 2)^17^.

**Figure 1:**
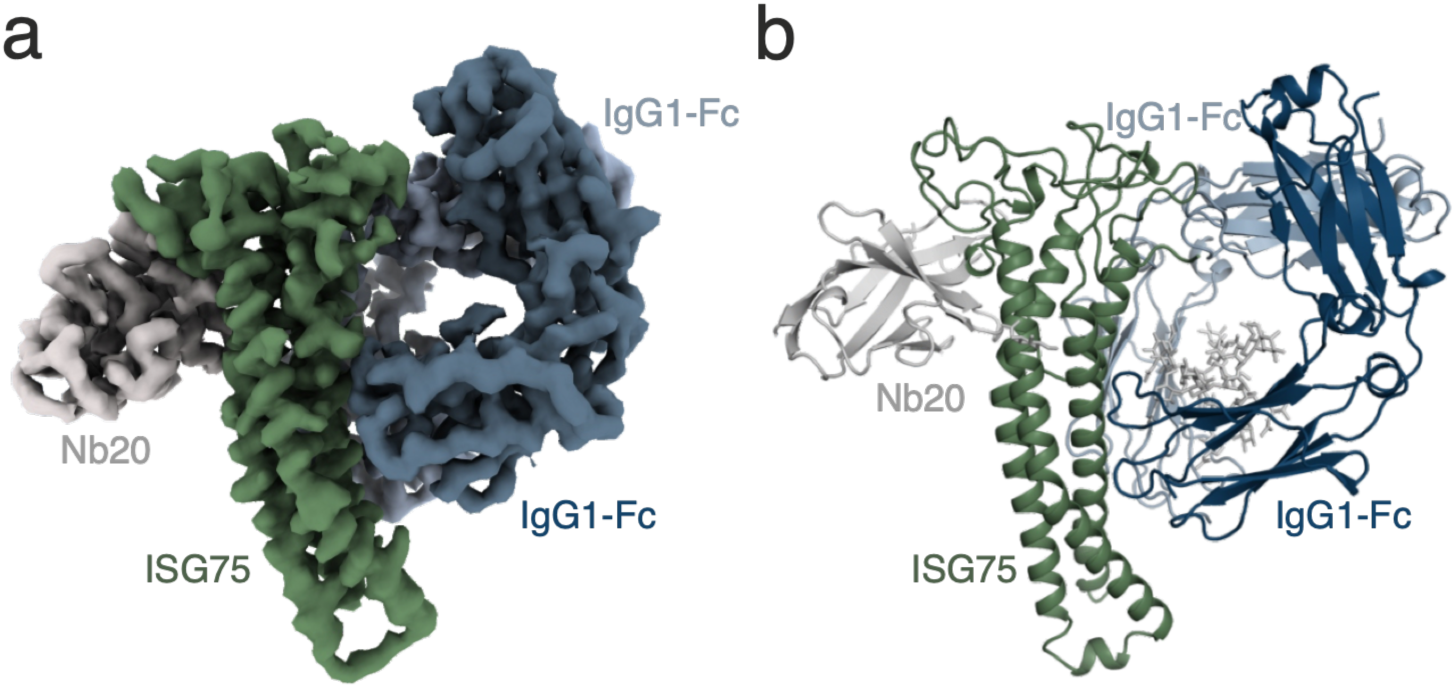
Cryo-EM density and structure of the ISG75–nb20–IgG1-Fc complex. **a.** Cryo-EM density map of ISG75–nb20–IgG1-Fc at 3.3 Å resolution. **b.** Cartoon representation of ISG75 in complex with nb20 and IgG1-Fc. ISG75 is shown in green, IgG1-Fc subunits in light blue (IgG1-Fc_A_) or dark blue (IgG1-Fc_B_) and nb20 in grey. The *N*-linked glycans at IgG1 Asn297 are shown as grey sticks.

Despite the twofold symmetry of the IgG1-Fc dimer, all cryo-EM classes contained a single ISG75 molecule bound to IgG-Fc, indicating a 1:1 binding stoichiometry. Although a 2:1 complex is theoretically possible, structural modelling revealed extensive steric clashes between two simultaneously bound ISG75 molecules as well as an arrangement that is incompatible with the positioning of the IgG hinge regions (Supplementary Figure 3). These observations explain why only a single ISG75 molecule binds each IgG1-Fc dimer.

### Structure of the ISG75–IgG-Fc complex

The structure of ISG75 in complex with IgG1-Fc is highly similar to the previously determined crystal structure of ISG75^11^, with a root-mean-square deviation (RMSD) of 1.38 Å over 250 aligned Cα atoms (Supplementary Figure 4a). In particular, the IgG1-Fc–binding interface is virtually unchanged, indicating that binding to IgG1-Fc does not induce any major conformational rearrangements in ISG75. Nb20 binds the membrane-distal face of ISG75 opposite the IgG1-Fc-binding site and therefore is unlikely to contribute directly to the binding interface, suggesting that it stabilizes the complex by reinforcing the overall conformation of ISG75 (Figure 1b). The overall conformation of IgG1-Fc in the ISG75-bound complex closely resembles that observed in previously reported structures of free human IgG1-Fc^18,19^ with an RMSD of 1.51 Å over 410 aligned Cα atoms (Supplementary Figure 4b). Likewise, the biantennary G1F *N*-glycan attached to Asn297 adopts the characteristic conformation observed in previously reported IgG1-Fc structures.

### ISG75–IgG1-Fc interaction

ISG75 engages IgG1-Fc through three discrete interaction sites across the two CH2 domains of the Fc dimer (Figure 2). The interaction is dominated by electrostatic contacts centred on two α-helices of the ISG75 head domain.

**Figure 2:**
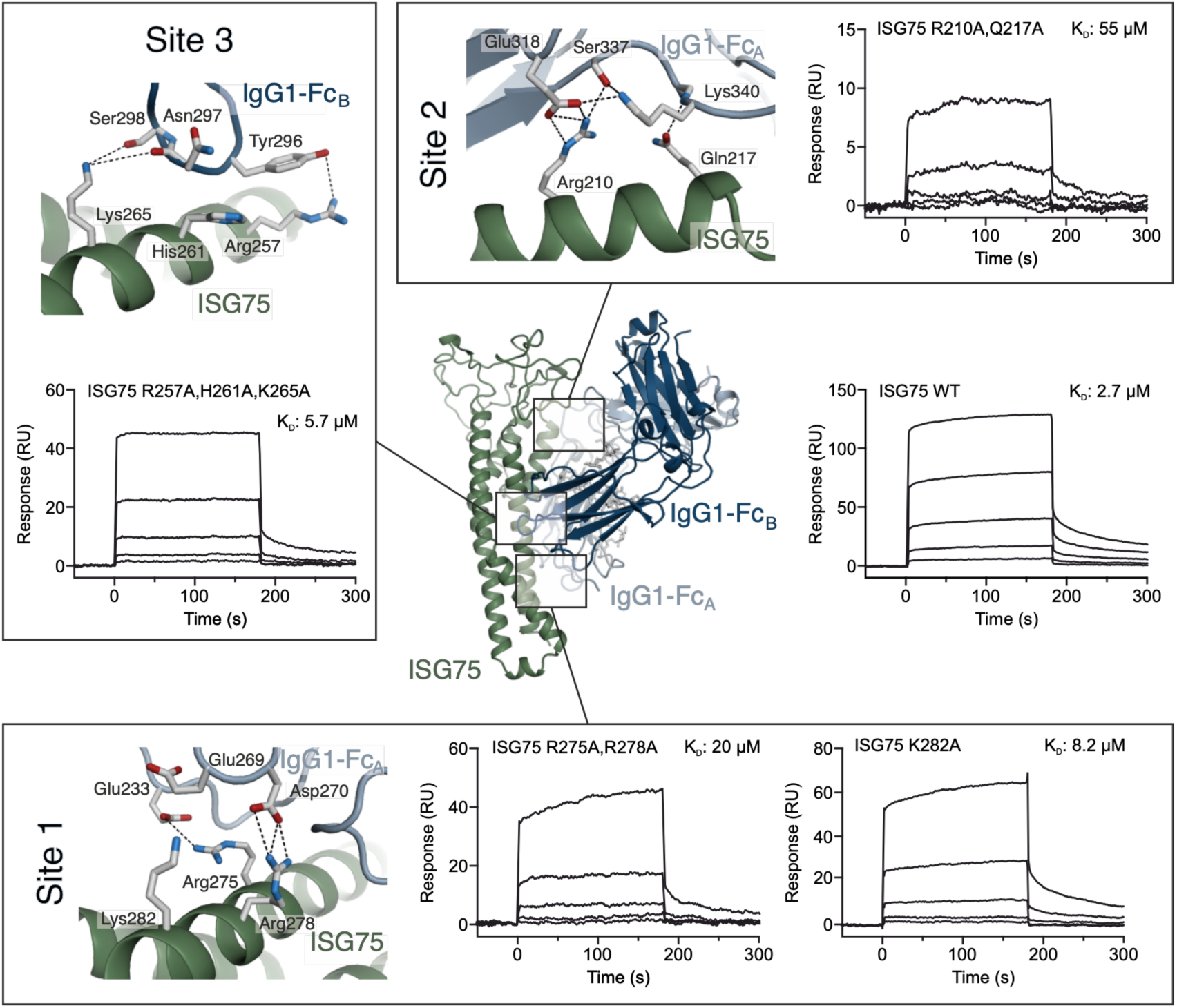
Structural basis of the ISG75–IgG1 Fc interaction. ISG75 engages IgG1-Fc through three distinct binding interfaces (sites 1–3), highlighted on the structure of the ISG75–IgG1-Fc complex (center). Enlarged views of each interface are shown in the boxed panels together with SPR sensorgrams of IgG1-Fc binding to immobilized ISG75 variants carrying mutations within the corresponding binding site. Residues participating in the interactions are shown as sticks, and hydrogen bonds and salt bridges are indicated by dashed lines. K_D_ values derived from SPR measurements are indicated in the upper-right corner of each sensorgram. An SPR sensorgram for the interaction between wild-type ISG75 and IgG1-Fc is shown to the right of the structure.

Site 1 is formed by residues Arg275, Arg278 and Lys282 on ISG75 helix 6. Arg275 forms a salt bridge with Glu233 located in the lower hinge region of IgG1-Fc_A_, whereas Arg278 forms a salt bridge with Asp270 located in the BC loop of the IgG1-Fc_A_ CH2 domain. Lys282 is positioned to interact with Glu269 in the BC loop; however, the Glu269 side chain adopts a rotamer directed away from Lys282, suggesting that this interaction is weak or transient. Consistent with these structural observations, alanine substitution of Arg275 and Arg278 caused an approximate 7-fold decrease in affinity for IgG1-Fc as determined by surface plasmon resonance (SPR), whereas substitution of Lys282 resulted in an approximately 3-fold decrease in affinity (Figure 2).

Site 2, centred on helix 5 of ISG75, also forms an interaction interface with IgG1–Fc_A_. Arg210 participates in interactions with a triad of residues located within the F- and G-strand region of the IgG1–Fc_A_ CH2 domain, comprising Glu318, Ser337 and Lys340, while Gln217 forms a hydrogen bond with the backbone amide of Lys340. Alanine substitution of Arg210 and Gln217 resulted in an approximately 20-fold reduction in affinity, demonstrating that this interface contributes substantially to ISG75–IgG1-Fc complex formation.

Site 3 is located on helix 6 of ISG75 but, unlike sites 1 and 2, interacts with the second Fc chain (IgG1-Fc_B_). Lys265 forms electrostatic interactions with Ser298 and the backbone carbonyl of Asn297 within the C’E loop of the CH2 domain, while Arg257 and His261 contact Tyr296.

Alanine substitution of Arg257, His261 and Lys265 resulted in an approximately 2-fold reduction in binding affinity, indicating that this interface contributes relatively little to the overall formation of the ISG75–IgG1-Fc complex.

### ISG75 interaction with the IgG-Fc N-glycan

In addition to extensive contacts with the protein surface of IgG1-Fc, ISG75 also interacts with the conserved *N*-glycans attached to Asn297 (Figure 3). Residues Glu209 and Glu213 of ISG75 interact with the terminal GlcNAc residue on the α1,3 arm of the *N*-glycan attached to IgG1-Fc_A_. Alanine substitution of Glu209 and Glu213 markedly reduces binding to IgG1-Fc by almost 20-fold, demonstrating that *N*-glycan recognition contributes substantially to the ISG75–IgG1-Fc interaction.

**Figure 3:**
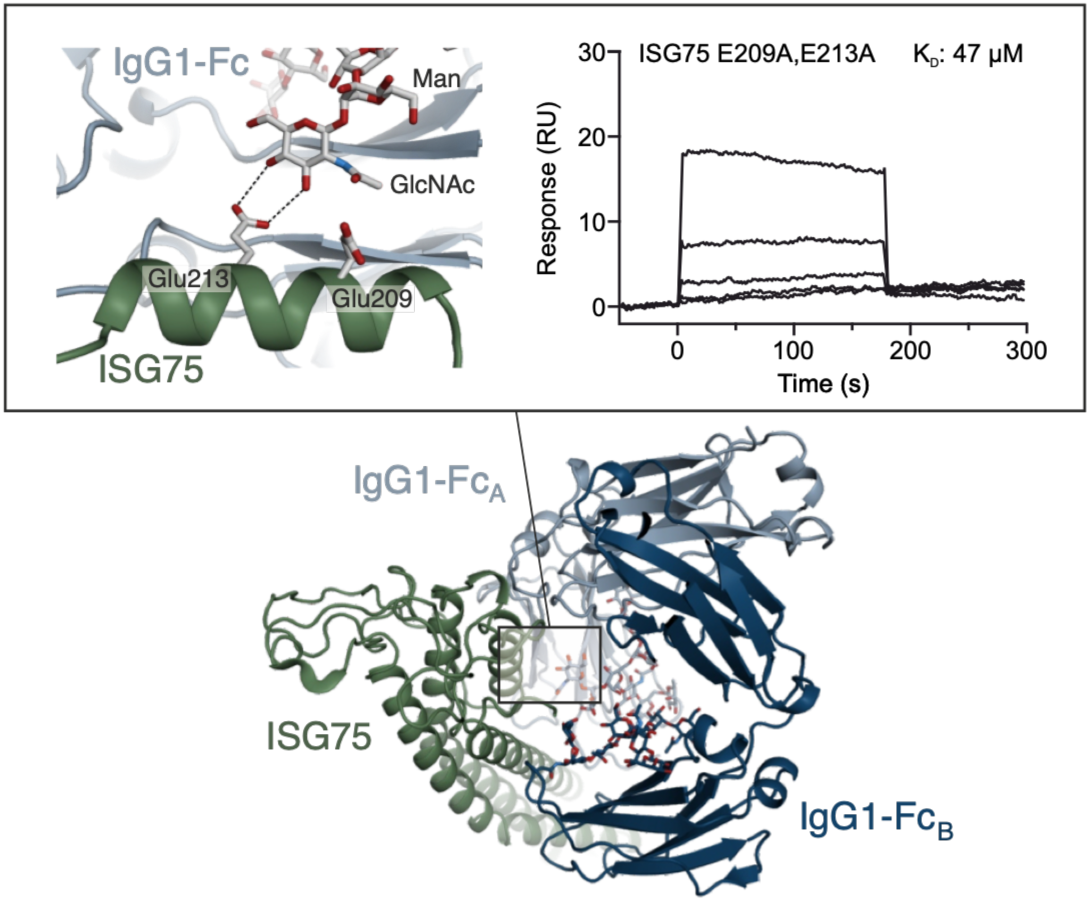
**Interactions between ISG75 and the *N*-glycans of IgG1-Fc**. The *N*-glycan attached to Asn297 of IgG1-Fc_A_ that interacts with ISG75 is highlighted on the structure of the ISG75–IgG1-Fc complex. An enlarged view of the N-glycan interface is shown in the boxed panel together with SPR sensorgrams of IgG1-Fc binding to immobilized ISG75 carrying the E209A/E213A double substitution. In wild-type ISG75, Glu209 and Glu213 interact with the terminal GlcNAc residue on the α1,3 arm of the N-glycan. Residues participating in the interactions are shown as sticks, and hydrogen bonds and salt bridges are indicated by dashed lines. *K_D_* values derived from SPR measurements are indicated in the upper-right corner of each sensorgram.

To further investigate the contribution of Fc glycosylation to ISG75 binding, we expressed human IgG1 in a panel of glycoengineered CHO cell lines^20^ and determined the binding affinities of the resulting IgG1 glycoforms for ISG75 by SPR (Figure 4). IgG1 produced in *B4galt1/Fut8* double-knockout cells carries G0 *N*-glycans lacking both the core fucose and terminal galactose residues. This glycoform bound ISG75 with an affinity comparable to that of IgG1 produced in wild-type CHO cells, which predominantly carries G0F *N*-glycans, consisten with the structural data indicating that the core fucose is not part of the binding site for ISG75.

**Figure 4:**
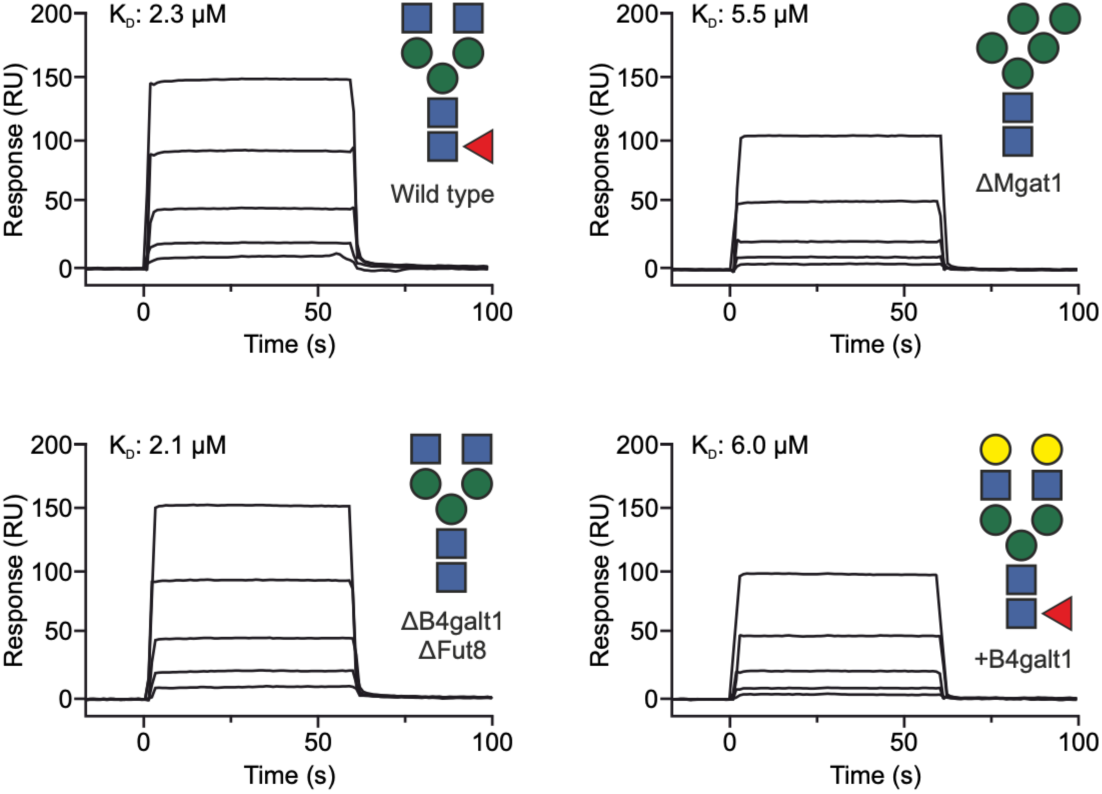
ISG75 binding to glycoengineered IgG1 glycoforms. SPR sensorgrams showing the binding of ISG75 to IgG1 glycoforms. The predominant *N*-glycan structure of each IgG1 glycoform, as previously characterized^20^, is shown adjacent to the corresponding sensorgram. *Kd* values derived from the SPR measurements are indicated in the upper-left corner of each sensorgram.

In contrast, IgG1 produced in *Mgat1* knockout cells, which predominantly carries Man5 high-mannose *N*-glycans owing to their inability to synthesize complex *N*-glycan thesis, exhibited an approximately 3-fold reduction in affinity for ISG75. This reduction is consistent with the structural observation that Glu209 and Glu213 interact with the terminal GlcNAc residue on the α1,3 arm of the complex-type Fc *N*-glycan, which is absent in the Man5 glycoform.

Finally, overexpression of *B4GALT1* yielded the production of IgG1 carrying predominantly fully galactosylated G2F *N*-glycans, which also exhibited an approximately 2-fold reduction in affinity for ISG75. This observation suggests that galactosylation of the Fc *N*-glycan may interfere with ISG75 recognition of the terminal GlcNAc residue, in agreement with the structural model in which Glu209 and Glu213 interact with the exposed GlcNAc residue on the α1,3 arm.

Together, these results demonstrate that ISG75 recognizes IgG1-Fc through multiple interfaces spanning both IgG1-Fc chains. The major binding sites are concentrated on one Fc chain (IgG1-Fc_A_), where contacts at sites 1 and 2, together with recognition of the terminal GlcNAc residue of the *N*-glycan on Asn297, make substantial contributions to ISG75 binding. In contrast, direct contacts with the second IgG1-Fc chain (IgG1-Fc_B_) contributes only relatively weak interactions through site 3.

### Generation and validation of ISG75 and ISG65 inhibitors

Targeting the immune evasion mechanisms of *T. brucei* represents a promising therapeutic strategy for the treatment of HAT. Recent studies have revealed that, in addition to ISG75, the functionally related receptor ISG65 also plays a previously unrecognized role in suppressing host immunity. Together, these findings identify these ISGs as attractive therapeutic targets, raising the possibility that inhibitors of ISG75 and ISG65 could restore antibody- and complement-mediated immune effector functions and thereby promote parasite clearance by the host immune system.

To generate inhibitors of ISG75 and ISG65, we immunized a llama with the extracellular domains of both proteins and isolated a panel of high-affinity VHH nanobodies by phage display. Among these, anti-ISG75-nb34 and anti-ISG65-nb1 strongly bound their respective targets with high affinity and efficiently disrupted ligand binding, almost completely abolishing the interactions between ISG75 and IgG1-Fc (Figure 5a) and between ISG65 and C3d (Figure 5b).

**Figure 5:**
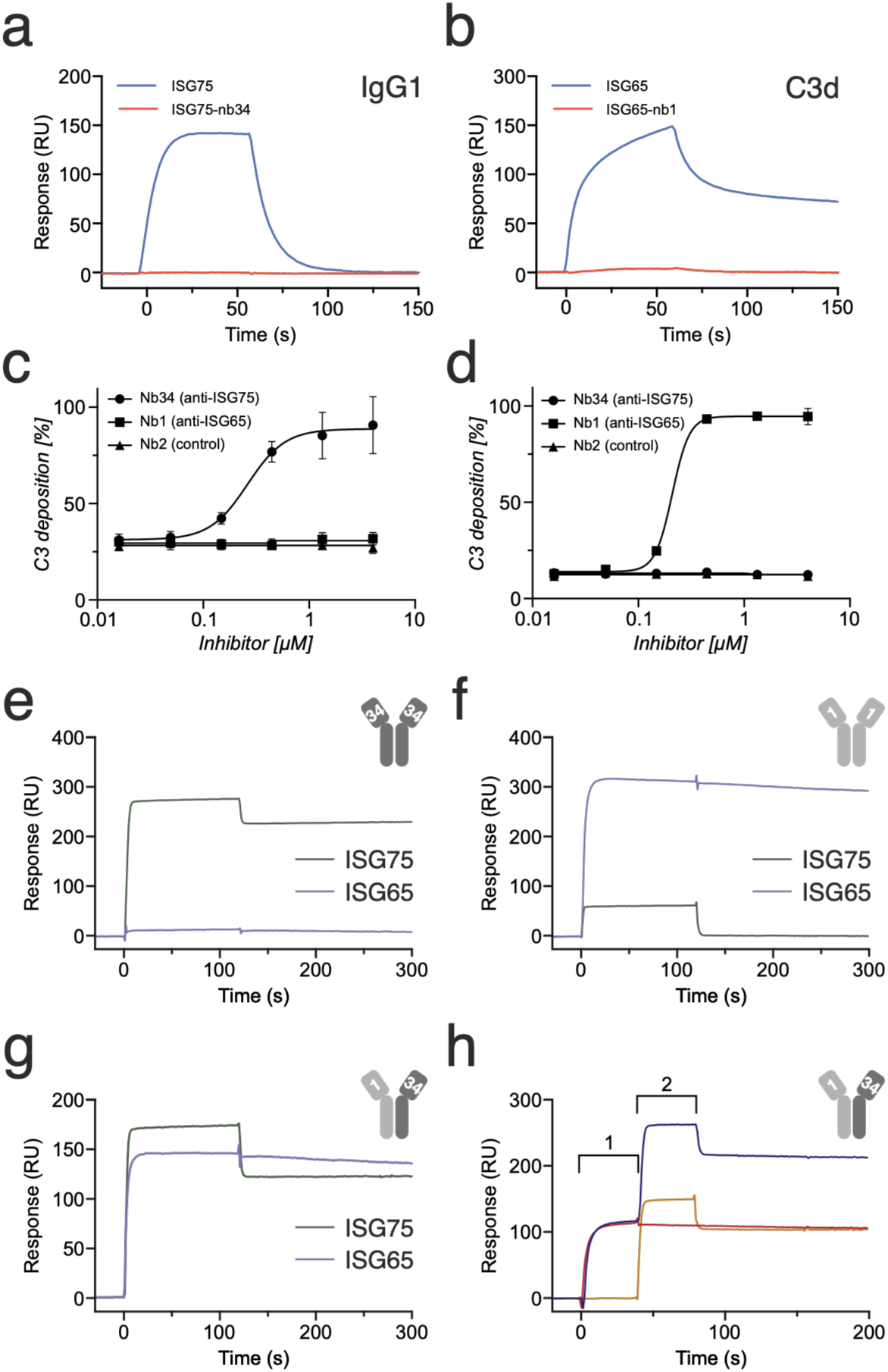
Nanobodies targeting ISG75 and ISG65 inhibit their ligand binding and complement inhibitory functions. **a.** SPR sensorgrams of ISG75 alone (blue) or in complex with nb34 (red) binding to immobilized IgG1. **b.** SPR sensorgrams of ISG65 alone (blue) or in complex with nb1 (red) binding to immobilized C3d. **c, d.** Complement assays measuring C3 fragment deposition following activation of the classical pathway on IgG1-coated surfaces (c) or the alternative pathway on zymosan-coated surfaces (d). ISG75 (c) or ISG65 (d) was included at a fixed concentration that produced approximately 75–85% inhibition of C3 fragment deposition and increasing concentrations of nanobodies were added to assess restoration of complement activity, i.e., deposition of complement factors. Data points represent the mean of three technical replicates, and error bars show the SD (n = 3). **e, f, g.** SPR sensorgrams of ISG75 and ISG65 binding to immobilized nb34-Fc (e) and nb1-Fc (f), heterodimeric nb34/nb1-Fc (g). **h.** SPR double-injection experiment demonstrating sequential binding of ISG65 and ISG75 to immobilized heterodimeric nb34/nb1–Fc. Injection sequences were as follows: red, 1^st^ ISG65, 2^nd^ HBS; orange, 1^st^ HBS, 2^nd^ ISG75; purple, 1^st^ ISG65, 2^nd^ ISG75.

We next assessed whether these nanobodies could restore complement activation in functional assays. In the classical pathway assay, a fixed concentration of ISG75 reduced C3 deposition by approximately 75%. Titration of anti-ISG75-nb34 restored C3 deposition in a concentration-dependent manner, whereas anti-ISG65-nb1 and a control nanobody had no effect (Figure 5c).

Conversely, in the alternative pathway assay, a fixed concentration of ISG65 inhibited C3 deposition by approximately 85%. Under these conditions, only anti-ISG65-nb1 restored C3 deposition, while anti-ISG75-nb34 and the control nanobody had no effect (Figure 5d). Together, these results demonstrate that anti-ISG75-nb34 and anti-ISG65-nb1 specifically neutralize the immune-evasion activities of their corresponding targets, restoring complement activation through the classical and alternative pathways, respectively.

Fusion of anti-ISG75-nb34 or anti-ISG65-nb1 to a human IgG1-Fc domain has the potential to confer a dual mechanism of action. The nanobody moiety would neutralize the immune-evasion functions of ISG75 or ISG65, as demonstrated above, while the fused Fc domain would simultaneously engage host immune effector mechanisms at the parasite surface, ultimately promoting parasite clearance.

To evaluate whether fusion to an IgG1-Fc domain affects the antigen binding by the nanobodies, anti-ISG75-nb34-IgG1-Fc and anti-ISG65-nb1-IgG1-Fc were expressed in HEK293F cells and analysed by SPR (Figure 5e,f). Anti-ISG75-nb34-IgG1-Fc displayed biphasic binding to ISG75, comprising low-affinity and high-affinity binding components. We attribute the low-affinity interaction to the intrinsic binding of ISG75 to the Fc domain, whereas the high-affinity component likely reflects binding of ISG75 to the anti-ISG75-nb34 moiety. No binding to ISG65 was detected. Conversely, anti-ISG65-nb1-IgG1-Fc bound ISG65 with high affinity, while exhibiting only a low-affinity interaction with ISG75, consistent with recognition of the Fc domain by ISG75. Together, these results demonstrate that fusion to an IgG1-Fc domain does not compromise the ability of anti-ISG75-nb34 or anti-ISG65-nb1 to bind their respective targets.

Incorporation of anti-ISG75-nb34 and anti-ISG65-nb1 into a knob-into-hole heterodimeric IgG1-Fc scaffold^21^ would enable simultaneous targeting of both immune-evasion receptors within a single therapeutic molecule. Therefore, we generated a bispecific IgG1-Fc fusion comprising anti-ISG75-nb34 and anti-ISG65-nb1 and purified the heterodimer using a dual-tag strategy. SPR demonstrates that the heterodimer retains high-affinity binding to both ISG75 and ISG65 (Figure 5g). Furthermore, sequential injection experiments showed that the heterodimer can bind ISG75 and ISG65 simultaneously (Figure 5h).

## Discussion

ISG75 binds human IgG and inhibits downstream antibody effector functions, which likely contributes to host immune evasion by *T. brucei*^11^. Our cryo-EM structure provides a structural basis for this activity. ISG75 binds to one face of the IgG1-Fc dimer, forming an extensive interface that spans both Fc chains and contacts their Asn297-linked *N*-glycans. Superposition of the ISG75–IgG1-Fc complex with structures of IgG1-Fc bound to C1q^22^ or FcγRIIIb^23,24^ (Figure 6a,b) reveals extensive overlap between ISG75 and both effectors. Although FcγRs and the globular heads of C1q bind to one face of IgG-Fc near the lower hinge region, the opposite face remains, in principle, available for binding a second ligand. However, structural constraints at the lower hinge disfavour simultaneous binding on opposite faces of the Fc dimer because this arrangement would leave insufficient space to accommodate the hinge segments connecting Fc to the Fab arms^23,24^ (Supplementary Figure 3). The structure of the ISG75–IgG1-Fc complex suggests a similar constraint. ISG75 binds Fc near the lower hinge, and its position is predicted to prevent a second ISG75 molecule, an FcγR, or a C1q globular head from binding to the opposite face of Fc. Together, direct binding-site overlap and hinge-mediated steric exclusion explain how ISG75 can interfere with IgG-mediated effector functions. By blocking the recruitment of FcγR and C1q to parasite-bound IgG, ISG75 limits both classical complement activation and FcγR-mediated responses that contribute to parasite clearance (Figure 6c).

**Figure 6:**
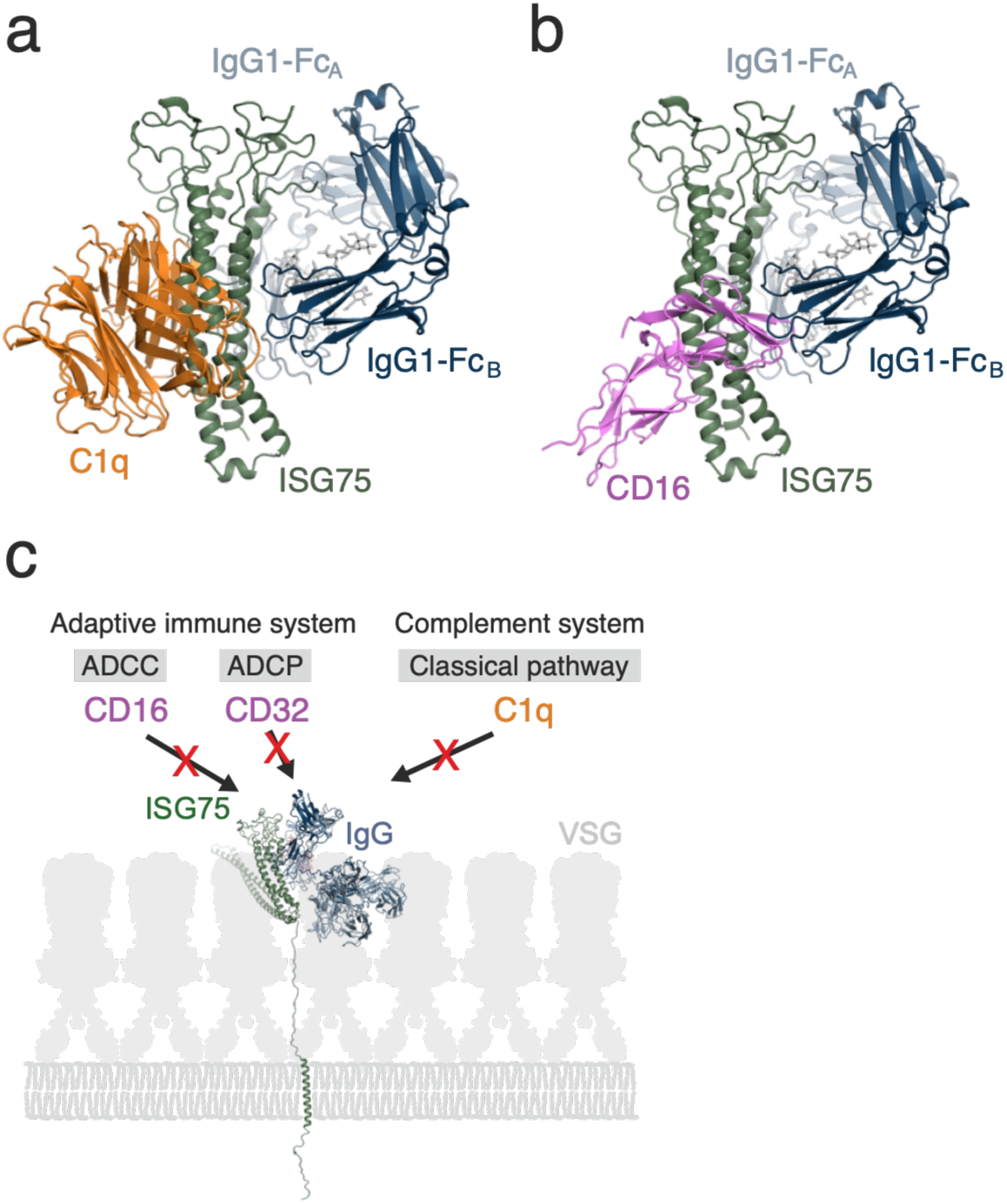
Structural model for ISG75-mediated inhibition of C1q and Fcγ receptor binding to IgG1. **a.** Structural model of simultaneous binding of ISG75 and C1q to IgG1-Fc, generated by superimposing the structure of the globular head domain of C1q bound to IgG1-Fc (PDB: 6FCZ)^22^ onto the structure of ISG75–IgG1-Fc complex. **b.** Structural model of simultaneous binding of ISG75 and CD16 to IgG1-Fc, generated by superimposing the structure of CD16 bound to IgG1-Fc (PDB: 1E4K)^23^ with the structure of the ISG75–IgG1-Fc complex. **c.** Proposed mechanism of ISG75-mediated immune evasion. ISG75 binds the Fc region of IgG1 antibodies recognizing epitopes on the trypanosome surface coat, thereby sterically blocking the interaction of IgG1 with C1q and FcγRs (CD16/CD32) and inhibiting complement activation and FcγR-mediated effector functions.

A notable feature of the ISG75–IgG1-Fc complex is the direct involvement of the conserved *N*-glycans attached to Asn297. The *N*-glycan at Asn297 of Fc is well established as an important determinant of IgG interactions with mammalian FcγRs^25^ and our structure reveals that ISG75 directly contacts the Asn297 *N*-glycan during IgG1-Fc recognition. In particular, Glu209 and Glu213 of ISG75 contact the terminal GlcNAc on the α1,3 arm of the *N*-glycan attached to one Fc chain (Fc_A_). Alanine substitution of these residues substantially reduced binding to IgG1-Fc.

Similarly, analysis of human IgG1 carrying predominantly Man5 high-mannose or fully galactosylated *N*-glycans at Asn297 showed reduced binding to ISG75 in both cases, likely because these *N*-glycan modifications disrupt contacts with the terminal GlcNAc on the α1,3 arm. Altering the Fc *N*-glycans had a smaller effect on binding affinity than mutating Glu209 and Glu213. This difference may reflect the conformational flexibility of the *N*-glycans, which could allow them to form alternative, less favorable contacts with ISG75. Changes in Fc glycosylation may also influence *N*-glycan conformation and accessibility through altered interactions with the Fc polypeptide. Previous studies have demonstrated distinct conformational dynamics and accessibility of the α1,3 and α1,6 arms of Fc *N*-glycans. Thus, recognition of the terminal GlcNAc on the α1,3 arm by ISG75 may reflect not only *N*-glycan specificity but also the spatial presentation of the *N*-glycan within the native Fc architecture^25^. Together, these findings show that ISG75 recognizes a composite epitope formed by the IgG1-Fc polypeptide and its Asn297-linked *N*-glycans.

We previously investigated the interaction of ISG75 with the four human IgG subclasses and found that it binds all four with affinities ranging from 0.12 to 6.38 µM^11^. ISG75 bound IgG3 with the highest affinity and IgG4 with the lowest. Mapping the residues contacted by ISG75 onto a sequence alignment of the four subclasses provided no clear structural explanation for these differences (Supplementary Figure 5). The IgG subclasses differ mainly in the hinge regions connecting the Fc domains to the Fab arms^26^. Because the ISG75-binding site is close to the lower hinge, differences in hinge conformation may affect binding. Variations in the *N*-glycans attached to Asn297 could also contribute. Recombinant IgG1 and IgG3, which were used in the affinity measurements, carry a greater proportion of *N*-glycans with a terminal GlcNAc on the α1,3 arm than recombinant IgG2 and IgG4^17^, which could contribute to their higher affinity for ISG75. Although the *N*-glycan profiles of recombinant IgG differ from those of native IgG, the higher affinities observed for IgG1 and IgG3 suggest that these subclasses may be particularly relevant targets of ISG75 during infection. From an evolutionary point of view, this makes good sense since IgG1 and IgG3 are generally the most effective at mediating ADCC and ADCP and at activating the classical complement pathway^27^.

ISG75 and ISG65 have been identified as two invariant surface glycoproteins expressed on the surface of trypanosomes, which interfere with host immunity. Their conservation across antigenic variants makes them attractive targets for restoring host immune activity irrespective of which VSG the parasite expresses. In order to explore the potential of inhibiting these receptors, we generated nanobodies targeting both ISG75 and ISG65.

Anti-ISG75-nb34 and anti-ISG65-nb1 strongly inhibited the binding of ISG75 to IgG and ISG65 to C3d, respectively. The nanobodies also counteracted ISG-mediated inhibition in the corresponding classical and alternative complement pathway assays. Furthermore, both nanobodies retained target binding in homodimeric and heterodimeric Fc-fusion formats.

Incorporating these inhibitory nanobodies into an Fc platform could be advantageous as the compounds, in addition to blocking ISG75 and ISG65 potentially also mediate binding of IgG-Fc to the surface of the parasite and thereby promote host immune clearance of the parasite.

These findings establish the feasibility of simultaneously targeting the two major invariant surface glycoproteins involved in *T. brucei* immune evasion within a single therapeutic molecule. Whether this bispecific construct can effectively neutralize ISG75- and ISG65-mediated immune evasion and promote immune-mediated clearance of live bloodstream trypanosomes will require further investigation.

The structural insights into ISG75-mediated inhibition presented here may also guide the development of engineered trypanosome-targeting IgG antibodies that resist ISG75-mediated inhibition while preserving or even enhancing IgG effector functions.

We show that increased galactosylation of the Asn297-linked *N*-glycan on IgG1-Fc reduces binding to ISG75. Fc galactosylation has also been shown to enhance C1q binding and complement-dependent cytotoxicity^28^, while removal of core fucose can increase IgG1 binding to FcγRIIIa and enhance antibody-dependent cellular cytotoxicity ^29^. Combining these *N*-glycan modifications may therefore enhance Fc-mediated immune responses when antibodies bind to the trypanosome surface, while reducing susceptibility to ISG75 inhibition.

Having shown that the ISG75 and ISG65 inhibitors restore C3 deposition in their respective complement assays, we can now ask whether they bind their targets on live trypanosomes and whether neutralising either receptor, or both together, promotes parasite clearance. ISG75 and ISG65 form part of a broader immune-evasion system that also includes a factor H receptor^30^ and a recently identified inhibitor of the C3bBb convertase^31^. Hence, our inhibitors provide a means to determine how much ISG75 and ISG65 each contribute to parasite survival while these additional defences remain intact, and whether targeting both receptors confers a greater effect on clearance than targeting either receptor alone.

## Materials and Methods

### ISG75 Constructs

Constructs for recombinant expression of ISG75 were generated as previously described^11^. The gene encoding residues 29–468 of *T. brucei* ISG75 (Lister strain 427, Tb427-8200), corresponding to the ectodomain was synthesized and cloned into the *EcoRI/XbaI* sites of the pPICZαA vector (Invitrogen, Cat. no. V195-20) for expression in *Pichia pastoris*. The gene encoding residues 29– 286 of *T. brucei* ISG75, corresponding to the head domain, was synthesized and cloned into the NdeI/XhoI sites of the pET-22b(+) vector (Novagen, Cat. no. 69744) for expression in *Escherichia coli*. Specific point mutations were introduced into the ISG75 constructs by site-directed mutagenesis using the In-Fusion HD Cloning Kit (Clontech, Cat. no. 102518).

### ISG75 (residues 29–468) expression and purification

Prior to transformation, the plasmid was linearized with *PmeI* (Fermentas, Cat. no. ER1341). The linearized constructs were electroporated into competent *P. pastoris* SuperMan5 cells (BioGrammatics, Cat. no. GS10010), and transformants were selected on YPDS agar containing 100 µg ml⁻¹ Zeocin (Invitrogen, Cat. no. R25001). Individual colonies were cultured overnight at 30 °C and 250 rpm in buffered glycerol-complex medium. For protein induction, cells were transferred to buffered methanol-complex medium and incubated for 72 hours at 30 °C and 250 rpm, with 1.5% methanol supplementation every 24 hours. Secreted ISG75 (residues 29–468) was purified directly from the culture supernatant using an immobilized anti-ISG75 nanobody (nb20) and eluted in 20 mM MES, pH 6.6, containing 3.6 M MgCl₂. The eluted protein was further purified by size-exclusion chromatography using a Superdex 200 Increase 10/300 GL column (Cytiva, Cat. no. 28-9909-44) equilibrated in 20 mM HEPES, pH 7.5, 150 mM NaCl, and 2 mM CaCl₂. Peak fractions were pooled and concentrated to 5 mg ml⁻¹ using Vivaspin centrifugal concentrators (Sartorius, Cat. no. VS0102).

### ISG75 (residues 29–286) expression and purification

ISG75 constructs were transformed into *E. coli* SHuffle T7 cells (New England Biolabs, Cat. no. C3026J). Cultures were grown in LB medium supplemented with 100 µg ml⁻¹ ampicillin and induced overnight at 20 °C with 0.2 mM IPTG. Harvested cells were resuspended in lysis buffer (20 mM HEPES, pH 7.6, 500 mM NaCl, 20 mM imidazole and 10% (v/v) glycerol) and lysed by sonication. The lysate was cleared by centrifugation at 30,000 × g for 20 minutes, and the supernatant was applied to a 5 ml HisTrap FF Crude column (Cytiva, Cat. no. 17528601) equilibrated in lysis buffer. Protein was eluted using a linear gradient of 20–500 mM imidazole (in 20 mM HEPES pH 7.6, 500 mM NaCl and 10% (v/v) glycerol). Eluted fractions containing ISG75 were pooled and further purified by size-exclusion chromatography using a Superdex 200 Increase 10/300 GL column equilibrated in 20 mM HEPES, pH 7.5, 150 mM NaCl, and 2 mM CaCl₂. Peak fractions were pooled and concentrated to 5 mg ml⁻¹ using Vivaspin centrifugal concentrators.

### Nanobody selection and validation

Nanobodies targeting ISG75 or ISG65 were generated by immunizing a llama (*Lama glama*) with a total of 500 µg of ISG75 residues 29–468 and 500 µg of ISG65 residues 23-349 (Capralogics).

Peripheral blood lymphocytes were isolated from a post-immunization blood sample, and total RNA was extracted. First-strand cDNA was synthesized using the SuperScript III First-Strand Synthesis System (Invitrogen, Cat. No. 18080051) with random hexamer primers. Variable domains of heavy-chain-only antibodies (VHHs) were amplified by PCR and cloned into a phagemid vector. The recombinant phagemids were transformed into *E. coli* TG1 cells (Amid Bioscience, Cat. no. TG1-201), followed by infection with M13 helper phage to produce a VHH-displaying M13 phage library. For target-specific selection, ISG75 or ISG65 was biotinylated using the ChromaLINK Biotin kit (ChromaLINK, Cat. no. B-1001) and subjected to two rounds of phage display panning on magnetic beads (Invitrogen, Cat. no. 65001), with increasing selection stringency. Monoclonal binders were identified by ELISA screening on 96-well MaxiSorp plates (Nunc, Cat. no. P6991) using an HRP-conjugated anti-M13 monoclonal antibody (Cytiva, Cat. no. 27-9421-01) and TMB substrate (Thermo Scientific, Cat. no. N301) for colorimetric detection.

Using this approach, specific nanobodies against ISG75 (denoted nb20 and nb34) and ISG65 (denoted nb1) were generated. A nanobody (nb2) selected against the receptor CD163 was used as a negative control.

### Nanobody expression and purification

Nanobody-coding sequences were cloned into the pET-22b(+) vector (Novagen, Cat. no. 69744) using *NcoI* and *XhoI* restriction sites to enable periplasmic expression and transformed into *E. coli* Rosetta (DE3) cells (Novagen, cat. #70954). Protein expression was induced with 0.5 mM IPTG when cultures reached an OD₆₀₀ of 0.6–0.9, followed by overnight incubation at 20 °C. Nanobodies were extracted from the periplasm using TES buffer (250 mM Tris-HCl, 5 mM EDTA, 20% [w/v] sucrose, pH 8.0), followed by osmotic shock in 5 mM MgSO₄. After removal of cellular debris by centrifugation at 30,000 *× g* for 20 minutes, the clarified supernatant was applied to a HisTrap FF Crude column and eluted by running a linear gradient from 20 to 500 mM imidazole (in 20 mM HEPES pH 7.6, 500 mM NaCl and 10% (v/v) glycerol). Fractions containing the nanobody were pooled and further purified by size-exclusion chromatography using a Superdex 75 Increase 10/300 GL column (Cytiva, Cat. no. 29-1487-21) equilibrated in buffer containing 20 mM HEPES, pH 7.5, 150 mM NaCl, and 2 mM CaCl₂.

### Proteolysis and purification of IgG-Fc

Infliximab (Merck, Cat. no. Y0002047) was digested with papain (Sigma-Aldrich, Cat. no. P4762) at a 1:50 (w/w) papain:IgG ratio in digestion buffer (20 mM NaH₂PO₄, 10 mM EDTA, and 50 mM L-cysteine, pH 7.0). The digestion was carried out at 22 °C for 2 hours with shaking. Immediately after cleavage, the reaction mixture was diluted 4-fold in cation exchange buffer A (20 mM sodium acetate, pH 5.0), applied to a 10 ml Source S column, and eluted with a 40 ml linear gradient of 0–25% buffer B (20 mM sodium acetate, pH 5.0, and 1 M NaCl). Fractions containing the Fc fragment with minimal Fab contamination were pooled and further purified by size-exclusion chromatography on a Superdex 200 Increase 10/300 GL column equilibrated in 20 mM HEPES, pH 7.5, 150 mM NaCl, and 2 mM CaCl₂. Peak fractions were pooled and concentrated to 5 mg ml⁻¹ using Vivaspin centrifugal concentrators.

### Cryo-EM sample preparation

ISG75 (residues 29–468) and nb20 were mixed at a 1:2 molar ratio, incubated for 1 hour at 22 °C, and purified by size-exclusion chromatography on a Superdex 200 Increase 10/300 GL column equilibrated in 20 mM HEPES, pH 7.5, 150 mM NaCl, and 2 mM CaCl₂. Fractions containing the ISG75–nb20 complex were pooled and concentrated to 5 mg ml⁻¹ using Vivaspin centrifugal concentrators. The ISG75_ecto_-nb20 complex and IgG-Fc (both at 5 mg ml⁻¹) were then mixed at a 1:1 molar ratio, incubated overnight at 4 °C, flash-frozen in liquid nitrogen, and stored at -80 °C.

### Cryo-EM data collection

Gold grids (Au-Flat R1.2/1.3 300 mesh) were glow discharged in a GloQube system (Quorum Technologies) with a current of 25 mA for 45 seconds. CHAPS was added to the ISG75–nb20–IgG-Fc complex to a final concentration of 0.02% (w/v) CHAPS and 3.0 mg mL^-1^ protein before application to the grids. The grids were vitrified on a Mark IV Vitrobot (Thermo Fisher Scientific) operated at 4°C and 100% relative humidity with a blot force of –8 and blot time of 6–8 seconds. Data were collected on a Titan Krios G3i instrument with an X-FEG operated at 300 kV and equipped with a Gatan K3 camera and a Quantum GIF energy filter (Gatan) operating in zero-loss mode using a slit width of 20 eV at the Aarhus University EMBION facility. Movies were collected using aberration-free image shift data collection in EPU (Thermo Fisher Scientific) as 1.5 s exposures in super-resolution mode at a physical pixel size of 0.647 Å per pixel with a total electron dose of 59.8 e^−^/Å^2^ fractionated over 56 frames. A total of 11,080 movies were collected with a defocus range of –0.6 to –1.8 µm.

### Cryo-EM image processing and reconstructions

Data processing were performed using cryoSPARC v4.7^32^. Each movie was subjected to Patch Motion Correction and Patch CTF Estimation. Initial particle picking was carried out by blob picking on a subset of 702 movies. The resulting particles underwent two rounds of 2D classification, and the selected particles were used to generate *ab initio* 3D reconstructions using 8 classes with a class similarity of 0.3. All *ab initio* classes were refined using heterogeneous refinement.

One class displaying features consistent with ISG75 was selected for homogeneous refinement followed by non-uniform refinement^33^. The resulting map was then used to train Topaz^34^ for particle picking across the full dataset (11,080 movies). Topaz-picked particles were subjected to two rounds of 2D classification, followed by *ab initio* reconstruction using 15 classes (class similarity 0.3), and heterogeneous refinement. A well-defined class was further enriched and cleaned through sequential rounds of heterogeneous refinement, using a combination of three good and three decoy reference maps. This process was repeated twice to enhance particle quality.

Particles from two high-quality classes were pooled and homogeneously refined. The resulting map was further refined using global and local CTF refinement, followed by non-uniform refinement and a final local refinement step, yielding a final reconstruction at 3.3 Å resolution from 109,381 particles.

### Model building and refinement

An initial model of the ISG75–nb20–IgG-Fc complex was constructed using the ISG75 crystal structure (PDB ID: 8RD2; residues 29–287) and AlphaFold3^35^ predictions for both the IgG-Fc and nb20. UCSF ChimeraX v1.6.1^36^ was used for map inspection and rigid-body fitting into the 3D reconstructions. Coot^37^ and ISOLDE^38^ were employed for manual model rebuilding and real-space refinement, model analysis and validation was performed using tools from the PHENIX package^39^. Final model validation was carried out using MolProbity^40^ (Table S1).

### Production of glycoengineered IgG1 glycoforms

Glycoengineered CHO cell clones stably expressing the human anti-rabies IgG1 antibody SO57 were previously established^20^. All CHO cells were cultured in a 1:1 (v/v) mixture of EX-CELL CHO CD Fusion serum-free medium (Sigma-Aldrich, Cat. no. 14365C) and BalanCD CHO Growth A medium (FUJIFILM Biosciences, Cat. no. 91128-1L) at 37 °C and 5% CO₂ with agitation at 120 rpm. For IgG production, cells were seeded at a density of 0.5 × 10⁶ cells mL^-1^ in medium without L-glutamine and cultured for 5 days. IgG was purified from the culture supernatants using a HiTrap Protein A HP column (Cytiva, Cat. no. 17-0403-01) according to the manufacturer’s instructions. The eluted IgG samples were further purified by size-exclusion chromatography on a Superdex 200 Increase 10/300 GL column equilibrated in 20 mM HEPES, pH 7.5, 150 mM NaCl.

### Assay for deposition of C3 fragments via the classical pathway

The effects of anti-ISG75-nb34, anti-ISG65-nb1, and the control nanobody (nb2) on the classical pathway of the complement system were examined by measuring the deposition of C3 fragments onto IgG-coated microtiter well surfaces. Microtiter wells were coated by overnight incubation with 5 μg ml⁻¹ of human IgG1 in 100 μl of PBS. Residual protein-binding sites were blocked by incubation of TBS (10 mM Tris-HCl pH 7.4, 145 mM NaCl) containing 1 mg ml⁻¹ human serum albumin for 1 h at room temperature, followed by washing three times in TBS/Tween (TBS with 0.05% (v/v) Tween 20). Thereafter, 100 µl normal human serum diluted to a final concentration of 0.4% (v/v) in 4 mM HEPES pH 7.5, 145 mM NaCl, 2 mM CaCl_2_, 1 mM MgCl_2_, was added to 100 µl of a fixed concentration of ISG75 (residues 29-286, 0.57 µM) together with 3-fold serial dilutions (4–0.016 µM) of anti-ISG75-nb34, anti-ISG65-nb1, or control nanobody (nb2). The final concentration of normal human serum was 0.2%. Serum and reagents were mixed at 4°C to prevent premature complement activation. The plates were then transferred to 37°C and incubated for 1.5 hours. The wells were then washed three times in TBS-Tween with 5 mM CaCl_2_ (TBS-Tween-Ca) and subsequently 100 µL of 0.5 µg ml⁻¹ of biotinylated anti-hC3d (Agilent Dako, Cat.no. A0063) in TBS-Tween-Ca was added to the wells, and incubated overnight at 4°C. The wells were washed three times in TBS-Tween-Ca and incubated with 0.1 µg ml⁻¹ streptavidin-Eu (PerkinElmer, Cat. no. 1244-360) in TBS-Tween containing 25 µM EDTA for 1 hour at room temperature. Subsequently, the plate was washed three times in TBS/Tween/Ca, followed by incubation with enhancement buffer (Ampliqon) for 2 min. Europium signal (counts per second) was measured by time-resolved fluorometry on a VICTOR 5 plate reader (PerkinElmer).

### Assay for deposition of C3 fragments via the alternative pathway

The effect of anti-ISG75-nb34, anti-ISG65-nb1, and control nasnobody (nb2) on the alternative pathway of the complement system were examined by measuring the deposition of C3 fragments onto zymosan-coated microtiter well surfaces. Microtiter wells were coated by overnight incubation with 100 µl of 20 mg ml⁻¹ zymosan in 50 mM sodium carbonate, pH 9.6. Residual protein-binding sites were blocked by incubation with TBS (10 mM Tris-HCl pH 7.4, 145 mM NaCl) containing 1 mg ml⁻¹ human serum albumin for 1 h at room temperature, followed by washing three times in TBS-Tween (TBS with 0.05% (v/v) Tween 20). Thereafter, 100 µl of normal human serum diluted to 11% (v/v) in 10 mM HEPES pH 7.5, 140 mM NaCl, 10 mM EGTA, 5 mM MgCl_2_, was added to a fixed concentration of ISG65 (residues 23–349, 0.57 µM) together with 3-fold dilutions (starting at 4 µM and ending at 0.016 µM) of anti-ISG75-nb34, anti-ISG65-nb1, and control nanobody (nb2). The mixture of serum and reagents was incubated on ice for 30 minutes before transfer to the wells. The plates were subsequently incubated for 1.5 hours at 37°C. The wells were then washed three times with TBS-Tween. Next, 100 µl of 0.75 µg ml⁻¹ biotinylated anti-hC3d (Agilent Dako, Cat.no. A0063) in TBS-Tween was added to the wells, followed by a 2-hour incubation at room temperature. The wells were washed three times in TBS-Tween, then incubated with 1 µg ml⁻¹ streptavidin-Eu (PerkinElmer, Cat. no. 1244-360) in TBS-Tween containing 25 µM EDTA, for 1 h at room temperature. Subsequently, the plate was washed three times in TBS-Tween, followed by incubation with enhancement buffer (Ampliqon) for 2 min. Europium signal (counts per second) was measured by time-resolved fluorometry on a VICTOR 5 plate reader (PerkinElmer).

### Expression and purification of ISG75/ISG65 inhibitors

Constructs for recombinant expression of ISG75/ISG65 inhibitors were generated by synthesizing genes encoding anti-ISG75-nb34 or anti-ISG65-nb1 in-frame with IgG1-Fc (WT or T366W (knob) or T366S/L368A/Y407V (hole)) and cloning into the *HindIII/XhoI* sites of pcDNA3.1/Zeo(+) (Thermo Fisher Scientific, Cat. no. V86020). A Strep-tag and His-tag were included in the knob and hole variants, respectively, to facilitate purification of heterodimers. Constructs expressing anti-ISG75-nb34-IgG-Fc(WT) and anti-ISG65-nb1-IgG-Fc(WT) were individually transfected into HEK293F, whereas anti-ISG75-nb34-IgG-Fc(T366S/L368A/Y407V) and anti-ISG65-nb1-IgG-Fc(T366W) were co-transfected. Cells were transfected using 25,000 MW polyethylenimine (PEI, Polysciences, Cat. no. 23966). Plasmid DNA and PEI were mixed at a 1:6 (w/w) ratio in antibiotic-free RPMI medium (Thermo Fisher, Cat. no. 12633012) at a volume of 7 mL per L of culture and incubated for 15 min prior to addition to the cells at a density of 2.5 × 10⁶ cells ml⁻¹. The final DNA concentration was 1 μg ml⁻¹ of culture. At 16–18 hours post-transfection, glucose (0.8% (w/v) final concentration) and sodium butyrate (5 mM final concentration) were added. Cells were incubated for a total of 5 days before harvesting. Cell culture supernatants were collected by centrifugation and filtered. The supernatant was supplemented with 2 mM phenylmethylsulfonyl fluoride (Thermo Fisher, Cat no. 215740500), and the buffer was adjusted to 20 mM Tris-HCl, pH 8.0. Homodimeric anti-ISG75-nb34-IgG-Fc and anti-ISG65-nb1-IgG-Fc were purified using a HiTrap Protein A HP column as described for the IgG1 glycoforms. The anti-ISG75-nb34/anti-ISG65-nb1-IgG-Fc heterodimers were purified by applying the supernatant onto a StrepTrap XP column (Cytiva, Cat. no. GE29401322) and eluted in 20 mM Tris-HCl, pH 8.0, 150 mM NaCl and 2.5 mM desthiobiotin. Following exchange into a buffer containing 20 mM Tris-HCl, pH 8.0, 150 mM NaCl, the sample was applied to a HisTrap HP column and eluted using a linear gradient of 0–350 mM Imidazole in 20 mM Tris-HCl, pH 8.0, 150 mM NaCl. Samples were further purified by size-exclusion chromatography on a Superdex 200 Increase 10/300 GL column equilibrated in 20 mM HEPES, pH 7.5, 150 mM NaCl.

### Surface Plasmon Resonance

Surface Plasmon Resonance (SPR) measurements were performed using a Biacore 3000 instrument (Cytiva) with running buffer (10 mM HEPES pH 7.5, 150 mM NaCl, 2 mM CaCl₂, and 0.05% (v/v) Tween 20). Experiments were conducted at 25 °C with a data acquisition at 1 Hz. Sensorgrams were processed using BIAevaluation 4.1.1 software (GE Healthcare). Signals from the active flow cell were double-referenced by subtracting both the response from an in-line reference flow cell and a blank injection (0 nM analyte).

For interaction studies, an anti-ISG75 capture surface was generated by immobilizing ∼600 RU of nb20 in flow cells FC3 and FC4. ISG75 (residues 29–286, WT or mutants) was then captured in FC4 only to a level of ∼80 RU. Analytes were injected over both surfaces for 180 seconds, followed by a 180 second dissociation phase. Surfaces were regenerated between cycles with a 90 second injection of 10 mM glycine (pH 2.2). All injections were performed at a flow rate of 30 µl min^-1^.

For nanobody inhibition studies, recombinant wild-type human IgG1 was captured in the active flow cell (FC2) of a protein G coupled CM5 chip (Cytiva), or C3d was immobilized in the active flow cell. FC1 was used as the in-line reference. Next, 100 nM of ISG75 (residues 29–286) or ISG65, preincubated with or without 250 nM of the respective nanobodies (nb34 for ISG75 and nb1 for ISG65), were injected over both surfaces for 60 seconds. At the end of each round, flow cells were regenerated by a 30 second injection of 10 mM glycine pH 1.5.

## Data availability

The atomic coordinates have been deposited in the Protein Data Bank under accession code 28YH, and the cryo-EM map has been deposited in the Electron Microscopy Data Bank under accession code EMD-56966. All other data supporting the findings of this study are available from the corresponding author upon reasonable request.

## Acknowledgements

We are grateful to G. Ratz and M. Jørgensen for technical assistance. This research was supported by the Novo Nordisk Foundation (Grant #NNF23OC0086081 to C.B.F.A. and NNF24OC0088218 to Y.N.) and The Danish National Research Foundation (Grant DNRF196 to H.H.W and Y.N). We acknowledge the EMBION Cryo-EM Facility at iNANO, Aarhus University, for time under application ID 829.

## Author Contributions

A.V.A.: expression, purification, electron microscopy, structure determination, structure analysis, manuscript preparation. J.H.M.: cloning, expression, mutagenesis, purification, binding studies, manuscript preparation. A.G.H.: complement assays. Y.N.: expression, purification. H.H.W.: study design. S.T.: study design. C.B.F.A.: structure analysis, manuscript preparation and study design.

## Competing Interests

The authors declare no competing interests.

## Notes

### Competing Interest Statement

The authors have declared no competing interest.

