## Supplementary Information for "Structural basis for recognition of human IgG and inhibition of IgG effector functions by *Trypanosoma brucei* Invariant Surface Glycoprotein 75"

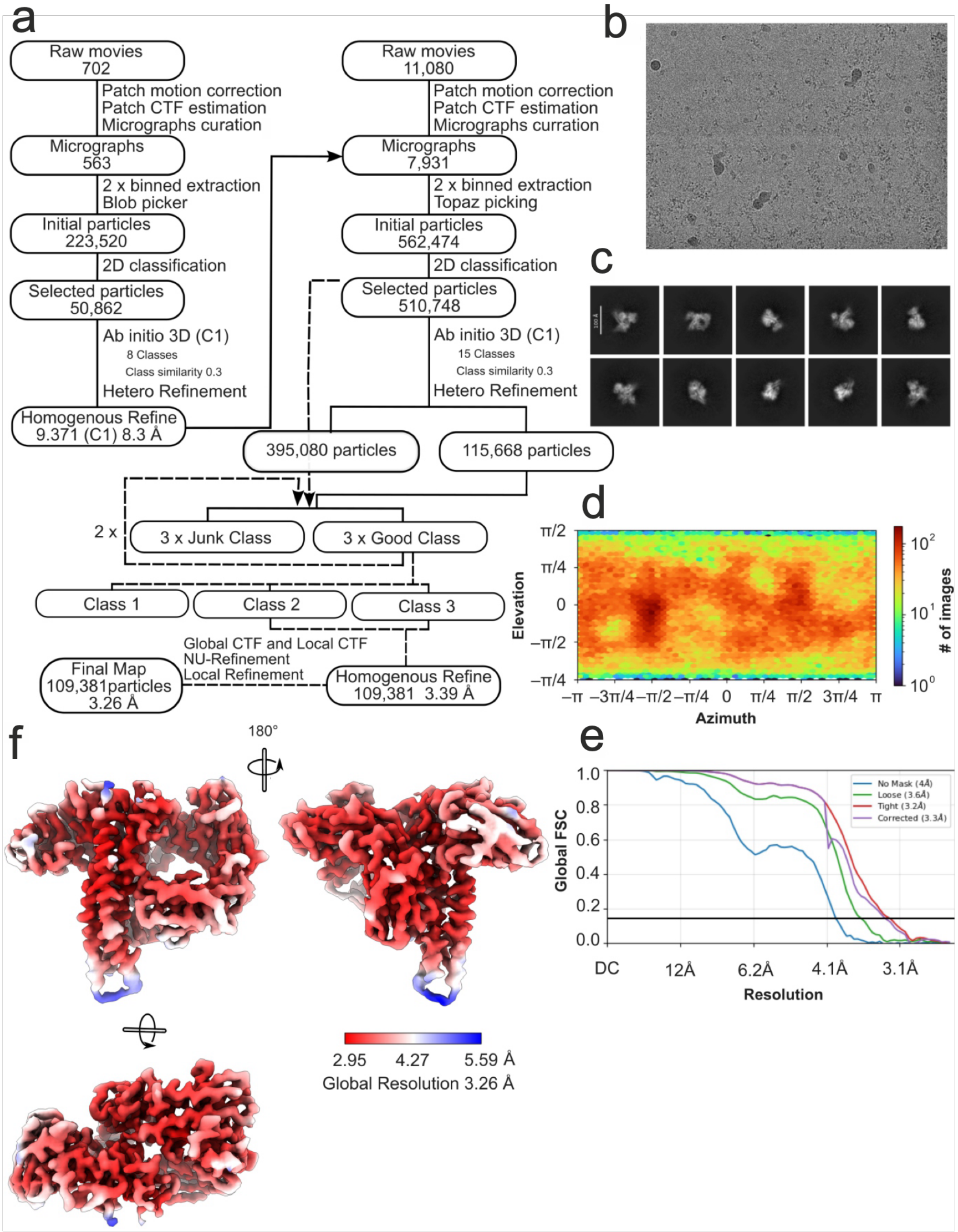


**Supplementary Figure 1. Cryo-EM data processing and map validation for the ISG75–IgG1-Fc complex.** **a.** Single-particle analysis workflow showing the processing and refinement steps used to generate the cryo-EM maps. **b.** Representative micrograph recorded at a defocus of −1.8 µm and shown after patch motion correction. **c.** Representative 2D class averages generated in cryoSPARC. Scale bar, 100 Å. **d.** Distribution of particle orientations determined in cryoSPARC. **e.** Global Fourier shell correlation (FSC) curves for the final reconstruction. The violet curve shows the FSC after mask correction in cryoSPARC. **f.** Local resolution estimates mapped onto the reconstruction shown in Figure 1a.

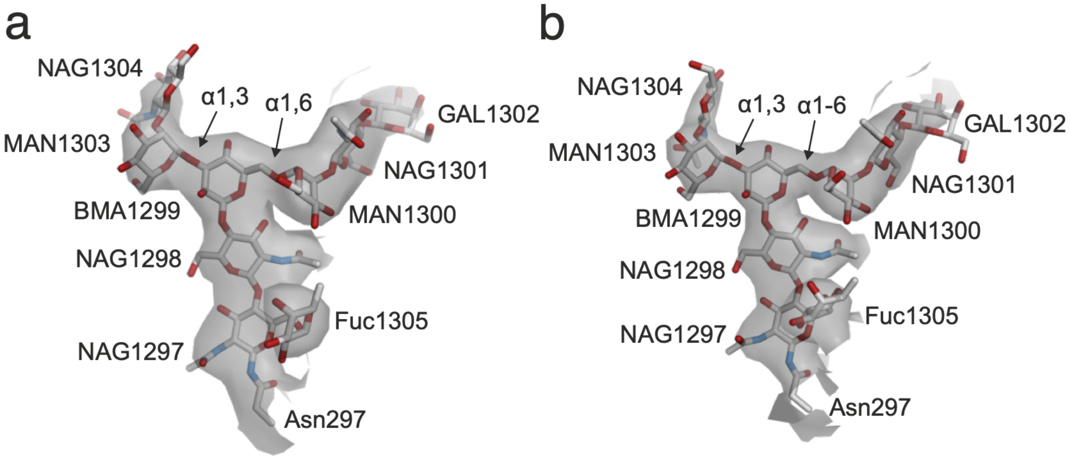


**Supplementary Figure 2. Cryo-EM density and atomic models of the Asn297-linked N-glycans in the ISG75–IgG1-Fc complex.** Close-up views showing the density of the N-glycan on each Fc heavy chain (**a.** $FC_A$, **b.** $FC_B$), with the corresponding atomic models fitted into the density.

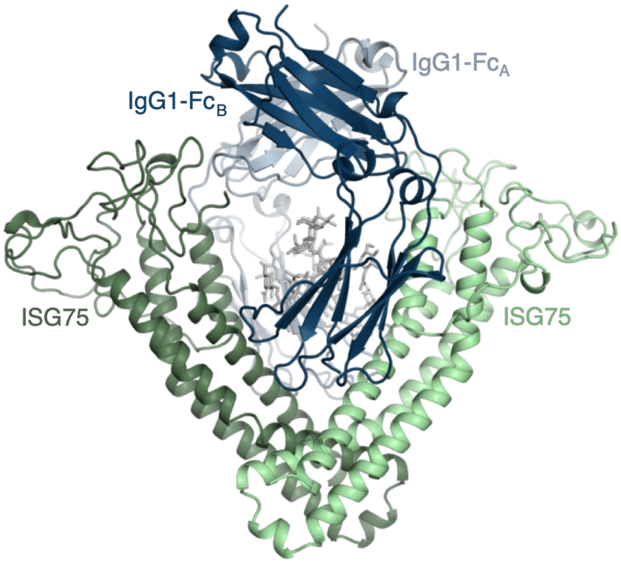


**Supplementary Figure 3. Structural model of a 2:1 ISG75–IgG1-Fc complex.** Cartoon representation showing two ISG75 molecules bound on opposite sides of IgG1-Fc. The model reveals extensive steric clashes between the two ISG75 molecules and leaves insufficient space to accommodate the IgG1 hinge, which connects the Fc and Fab regions. These steric constraints support the 1:1 stoichiometry observed in the cryo-EM reconstructions.

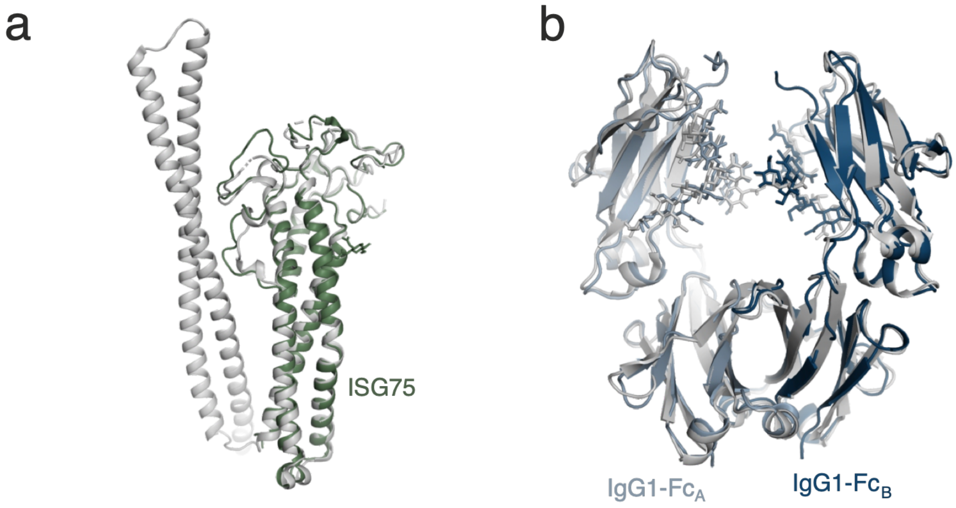


**Supplementary Figure 4. Superimposition of the ISG75–IgG1-Fc complex on crystal structures of ISG75 and IgG1-Fc. a.** Superimposition of ISG75 from the cryo-EM structure of ISG75–IgG1-Fc (green) on the crystal structure of ISG75 (8RD2, grey). **b.** Superimposition of IgG1-Fc from the cryo-EM structure of ISG75–IgG1-Fc (light blue and dark blue) on the crystal structure of IgG1-Fc (1FC1, grey).

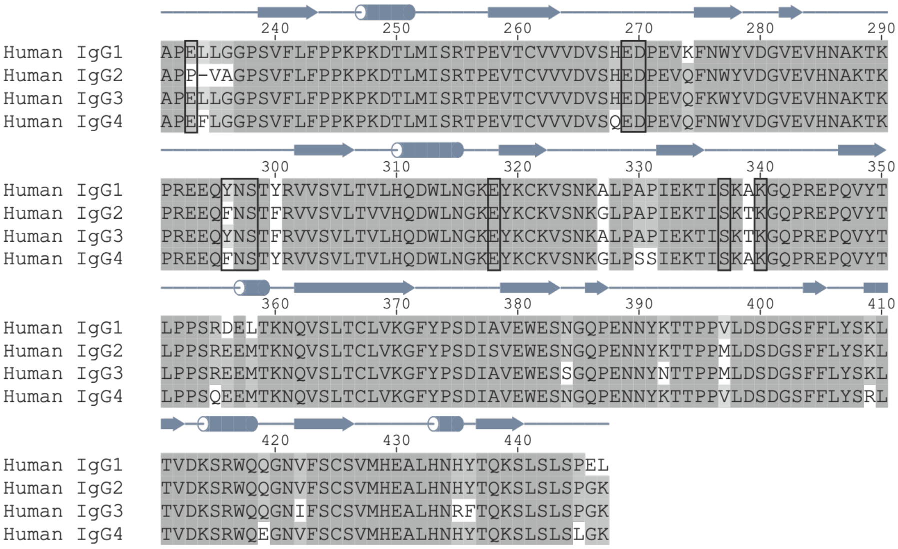


**Supplementary Figure 5. Sequence alignment of the four human IgG subclasses**. The alignment spans the Fc regions of IgG1–IgG4, corresponding to residues 231–447 of IgG1. Secondary structure elements are shown above the alignment. Black boxes mark positions at which IgG1-Fc residues directly contact ISG75 in the cryo-EM structure of the ISG75–IgG1-Fc complex.

### Supplementary table 1: Cryo-EM data collection, refinement, and validation statistics for the ISG75–IgG1-Fc complex

| | |
| --- | --- |
| **Data collection and processing** | |
| Electron Microscope | Titan Krios G3i |
| Camera | Gatan K3 |
| Voltage (kV) | 300 |
| Spherical Aberration (mm) | 2.7 |
| Pixel size (Å) | 0.647 |
| Total Exposure dose ($e^-/A^2$) | 59.8 |
| Magnification | 130,000x |
| Calibrated pixel size (Å) | 0.647 |
| Defocus range (µm) | -0.6 to -1.8 |
| Number of exposure fractions | 56 |
| **Image processing** | |
| Motion Correction | cryoSPARC v4.7 |
| CTF estimation | cryoSPARC v4.7 |
| Particle selection | cryoSPARC v4.7 |
| 3D classification and refinement | cryoSPARC v4.7 |
| Collected movies | 11,080 |
| Micrographs used | 7,931 |
| Particles picked | 562,474 |
| Particles in final stack | 109,381 |
| Symmetry imposed | C1 |
| **Refinement** | |
| PDB entry | 28YH |
| EMDB entry | EMD-56966 |
| Resolution (Å) | 3.26 |
| Model composition: | |
| Chains (#) | 4 |
| Atoms (#) | 6531 |
| Protein residues (#) | 801 |
| Ligands (#) | FUC:2, GAL:2, NAG:9, BMA:2, MAN:4 |
| Bond deviations (RMSD): | |
| Lengths (Å) | 0.003 |
| Angles (°) | 0.479 |
| MolProbity score | 1.38 |
| Clash Score | 3.10 |
| Rotamer outliers (%) | 0.43 |
| Cβ outliers (%) | 0 |
| CaBLAM outliers (%) | 1.40 |
| Peptide plane (%): | |
| Cis proline/general | 2.1/0 |
| Twisted proline/general | 0/0 |
| Ramachandran plot: | |
| Favored (%) | 95.96 |
| Allowed (%) | 4.04 |
| Outliers (%) | 0.00 |
| Rama-Z (RMSD): | |
| Whole | (N=793) 2.00 (0.31) |
| Helix | (N=190) 3.35 (0.37) |
| Sheet | (N=239) 1.28 (0.33) |
| Loop | (N=364) 0.30 (0.36) |
| ADP (B-factor): | |
| Iso/Aniso (#) | 6531/0 |
| Protein (min/max/mean) | 85.94/209.51/134.06 |
| Ligand (min/max/mean) | 120.36/190.96/150.93 |
| Resolution Estimates (Å) | |
| d FSC model (0/0.143/0.5) | 3.2/3.3/3.6 |
| Model vs Data | |
| CC (mask) | 0.80 |
| CC (box) | 0.83 |
| CC (peaks) | 0.75 |
| CC (volume) | 0.81 |
| Mean CC for ligands | 0.81 |
